# DREAM: Doppler Ridges Enhancement and Accumulation Mapping for Ultrasound Imaging of Small Vessels

**DOI:** 10.64898/2026.12.08.772153

**Authors:** Corentin Alix, Jonathan Porée, Matthieu Toulemonde, Mengxing Tang, Peter D. Weinberg, Kai Riemer, Romain Boulestreau, Vincent Hingot, Thierry Couffinhal, Jean Provost, Olivier Couture, Sébastien Salles

**Author notes:** Corresponding author. E-mail address (S. Salles).

## Abstract

Without contrast agent, ultrafast power Doppler cannot show a small vessel thinner than the point spread function. Ultrasound localization microscopy shows it much thinner, but it needs microbubbles and minutes of acquisition. We propose an intermediate approach that needs neither. In each frame, the blood signal of a vessel forms a bright elongated spot. The crest of this spot, its ridge, moves randomly from frame to frame but stays close to the vessel axis. Doppler Ridges Enhancement and Accumulation Mapping (DREAM) extracts these ridges for each flow direction and accumulates them over a few seconds. Each vessel then appears as a continuous line, narrower than in power Doppler. A simple model, tested on simulated tubes, explains why these lines are narrow and why opposite flows separate best. In a realistic simulation, vessels of 5–49 µm appeared as lines of 20–39 µm, instead of 79–99 µm with power Doppler. In a rat kidney, 2 s of contrast-free data revealed the cortical vessel tree with the geometry and flow directions of localization microscopy. Four of its vessels appeared 42–59 µm wide, versus 31–50 µm with localization microscopy and 144–181 µm with power Doppler. In a rabbit kidney, 5 s of data separated interleaved branches with opposite flows, which power Doppler merged into wide lobes. Through the mouse skull, the first 3 s of a microbubble bolus showed the penetrating cortical vessels seen by localization microscopy over 4 min. DREAM thus maps small vessels within seconds, with or without contrast agent.

## 1. Introduction

High-resolution visualization of blood microcirculation is needed to understand the physiology and pathology of various organs, as many diseases originate at the microscopic vascular level before manifesting macroscopically (Attwell et al., 2010; Iadecola and Nedergaard, 2007). Traditional ultrasound imaging techniques, such as Power Doppler (PD), show blood flow but often lack the spatial resolution needed to depict small blood vessels (Jones et al., 2011; Smith et al., 2021).

Ultrasound localization microscopy (ULM) overcomes this limitation (Christensen-Jeffries et al., 2015; Errico et al., 2015). Gas-filled microbubbles are injected intravenously at a concentration low enough for individual bubbles to appear sparsely in the field of view. Each bubble is localized precisely in each frame. At a very high frame rate, it can then be tracked as it flows through the vessels. Accumulating these positions reconstructs the vascular network beyond the diffraction limit, down to vessels much smaller than the wavelength (Zhang et al., 2019). ULM has imaged the microvasculature of the rat brain (McCall et al., 2023), rat kidney (Heiles et al., 2022), mouse brain (Lowerison et al., 2024; Wu et al., 2025), rabbit lymph node (Zhu et al., 2019), rabbit eye (Lei et al., 2023), chicken embryo (Kim et al., 2022), rat spinal cord (Claron et al., 2021) and primate brain (Xing et al., 2025), as well as the human brain (Denis et al., 2025) and liver (Huang et al., 2021). Beyond structural maps, ULM quantifies blood flow and velocity (Ghigo et al., 2024; Lee et al., 2026), and functional ULM has measured the increases in microbubble count, speed and vessel diameter during brain activation (Renaudin et al., 2022). Other super-resolution approaches exploit sparsity (Bar-Zion et al., 2018) or structured illumination (Ilovitsh et al., 2018).

Despite these capabilities, ULM faces practical limitations for clinical translation. A complete vascular map or a robust functional study typically requires 30 s to several minutes of acquisition (Christensen-Jeffries et al., 2015; Claron et al., 2021; Denis et al., 2025; Errico et al., 2015; Heiles et al., 2022; Kim et al., 2022; Lei et al., 2023; Lowerison et al., 2024; McCall et al., 2023; Wu et al., 2025; Xing et al., 2025; Zhang et al., 2019; Zhu et al., 2019), because the flow sets the trade-off between spatial resolution and acquisition time (Hingot et al., 2019). Such long acquisitions are sensitive to the motion of the patient or of the probe. Keeping the microbubble concentration stable over this time may also require continuous or repeated injections. This complicates the clinical workflow, may increase cost, and departs from the bolus injections of standard clinical protocols (Sidhu et al., 2018).

These limitations have motivated contrast-free approaches. Super-resolution ultrasound imaging using erythrocytes (SURE) uses the circulating red blood cells as targets instead of injected microbubbles (Jensen et al., 2024; Naji et al., 2024a, 2024b, 2025; Ráth et al., 2025). It needs no contrast agent and can produce images from a few seconds of data. Tracking the dense and uncorrelated scatterers of blood, however, is challenging (Naji et al., 2024a). SURE density images, which accumulate the detected peaks of the blood signal, can group vessels into bundles and may then hide the smaller vessels with weaker signals (Naji et al., 2024a). Compressing the blood signal to discrete points may also discard part of the blood information, and thus lengthen the acquisition needed to retrieve the vessels. Other contrast-free methods sharpen the PD image itself, by nonlinear beamforming such as null subtraction imaging (NSI) (Kou et al., 2024, 2026) or by sparse deconvolution (Zhang et al., 2026). Finally, deep networks have been trained to translate PD images into ULM-like images (Lin et al., 2026). Such a network is fast once trained, but it needs ULM images for training, and it must be constrained so that it does not translate false structures from the PD image (Lin et al., 2026).

In this work, we introduce Doppler Ridges Enhancement and Accumulation Mapping (DREAM), a contrast-free method designed to detect small blood vessels with high frame rate ultrasound. Unlike SURE, which compresses the envelope of the blood signal to discrete points at its local maxima, DREAM shrinks the envelope of each flow direction to a minimally connected ridge, one pixel wide. Along a vessel, this ridge fluctuates around the vessel axis from frame to frame. Accumulated over a few seconds, these ridges reconstruct the vessel. We evaluate DREAM with a simple model tested on simulated tubes, a simulation with known ground truth, and contrast-free acquisitions of the rat and rabbit kidneys, in comparison with PD, ULM, and SURE-like detection. Finally, we assess its potential on contrast-enhanced data, with the first seconds of a microbubble bolus in transcranial acquisitions of the mouse brain.

## 2. Theory

### 2.1. DREAM principle

Unlike ULM, which localizes isolated microbubbles, DREAM exploits the collective signal of the many red blood cells flowing through each vessel. In each frame, a vesselness filter and a morphological thinning reduce the envelope of this signal to its ridges, one-pixel-wide lines along the vessels (Lam et al., 1992; Wagner, 2020). In a vessel thinner than the PSF, the echoes of the red blood cells merge into a speckled band as wide as the PSF. Yet the ridge of this band stays close to the vessel, because all the echoes come from inside it. SURE relies on the same property of the blood speckle (Jensen et al., 2024). As the blood flows, the red blood cells under the PSF are renewed, and the ridge moves slightly around the vessel axis from frame to frame. DREAM accumulates these ridges on the vessel axis, whereas PD accumulates the band itself, as wide as the PSF. The model below, on the cross-section of a vessel, gives the width of this line (Fig. 1a–c).

**Figure 1:**
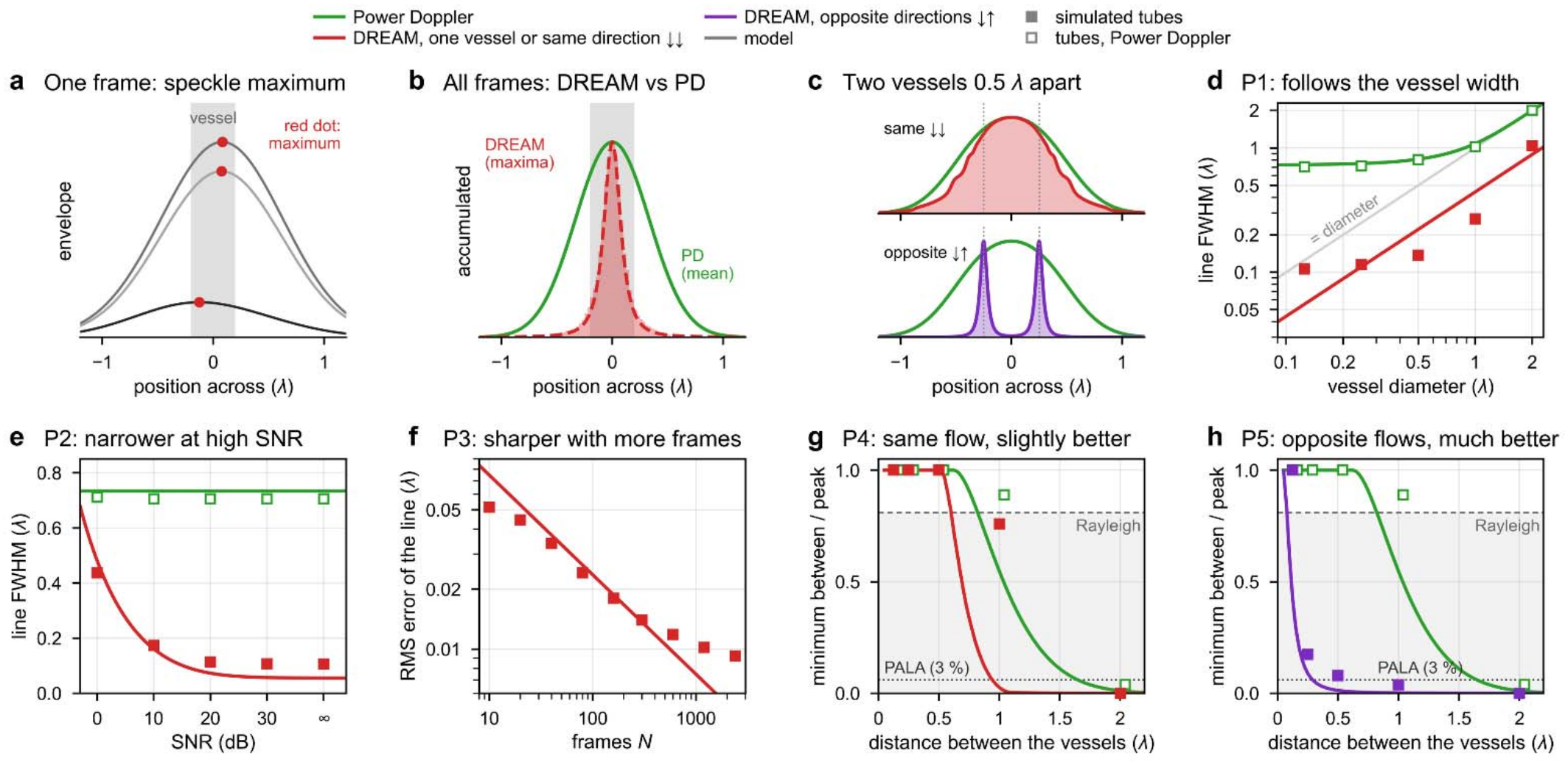
Model of DREAM across a vessel, and its five predictions. (a–c) Analytic model across vertical vessels, for a Gaussian lateral PSF without carrier (FWHM 1.03λ). (a) Envelope across a vessel 0.4λ wide (gray band) in three frames. The maximum (dot) is the ridge detected in each frame. (b) Over 20000 frames, the ridges form a thin DREAM line (dashed: Student’s t-distribution), whereas PD keeps the width of the PSF. (c) Two vessels 0.5λ apart: DREAM gives one line for the same flow, two lines for opposite flows. (d–h) The five predictions (lines) tested on tubes simulated with SIMUS, 25 µm wide and at 20 dB unless varied. (d) P1: line width versus tube diameter, without noise. (e) P2: line width versus SNR. (f) P3: error on the line position versus the number of frames. (g, h) P4 and P5: minimum between the two lines, relative to the peaks, versus the distance between two tubes, with the two flow directions processed together (g) or separately (h). The tubes are separated below the dashed line (Rayleigh criterion) or the dotted line (gap criterion of PALA).

### 2.2. A simple model across a vessel

Consider one flow direction and the cross-section of a vessel of width w, with u the position across it, u = 0 on its axis. Across the vessel, the blood signal of a frame is the sum of the echoes of the red blood cells (Jensen, 1996),

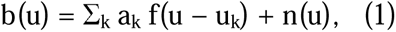

with u_k_ the position of the k-th red blood cell across the vessel, a_k_ the complex amplitude of its echo, whose phase is set by the axial position of the cell, f the amplitude PSF across the vessel, a Gaussian of standard deviation σ_⊥_, and n the noise. Eq. (1) is a coherent sum, in which the echoes interfere and form the speckle of the blood signal. When the vessel is not perpendicular to the beam, the cells under the PSF are spread over more than half a wavelength in depth. The phases of their echoes are then uniformly distributed, as in fully developed speckle (Wagner et al., 1983). In each frame, the ridge crosses the vessel at the maximum u_r_ of the envelope |b|. For a vessel narrower than the PSF, it lies at

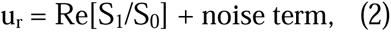

where S_0_ = Σ_k_ a_k_ is the sum of the echoes and S_1_ = Σ_k_ a_k_ u_k_ is the same sum weighted by the position of each red blood cell (derivation in Appendix A). S_1_/S_0_ is the center of mass of the red blood cells, weighted by their echoes. Its real part keeps only the part of each echo that is in phase with the total echo S_0_. S_0_ and S_1_ are independent circular Gaussian variables. The ridge position then follows a Student’s t-distribution with two degrees of freedom, as the apparent center of a complex radar target, or glint (Delano, 1953). Its scale s, the typical distance between the ridge and the vessel axis, is

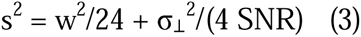

The first term comes from the blood speckle, which moves the ridge over about a fifth of the vessel width. The second comes from the noise, and grows with the PSF width and as the SNR decreases. The accumulated DREAM line is the distribution of the ridge positions, with a full width at half maximum (FWHM) of 2.17s (Fig. 1b). At high SNR the FWHM is narrower than the vessel (0.44w), whatever the PSF. For a very thin vessel, the noise term remains and sets the minimum width of the line. These results hold for a vessel aligned with an axis of the PSF, as in Fig. 1. In contrast, the PD profile is the intensity PSF convolved with the lumen, and is therefore never narrower than the PSF (Fig. 1b).

DREAM counts one ridge per frame and per position. The integral of the line thus depends neither on the width nor on the echogenicity of the vessel, whereas PD is proportional to w. As the blood flows, the red blood cells under the PSF are renewed each time the blood moves by the length ℓ of the PSF along the vessel. An acquisition of duration T thus gives K ≈ vT/ℓ independent speckle realizations, with v the blood velocity. In practice, the ridge stays within about σ_⊥_ of the axis. When the echoes nearly cancel on the axis, the envelope has two maxima near ±σ_⊥_, and the ridge falls on one of them. This cuts the tails of the Student’s t-distribution and keeps the variance finite. The position of the line, the mean of K independent ridge positions, then becomes more precise as 1/√K (Fig. 1f).

### 2.3. Flow direction and predictions

DREAM processes the two flow directions separately. As the center and the width of the Doppler spectrum both grow with the velocity (Jensen, 1996), the share of the energy that falls in the wrong direction channel depends only on the flow angle, except near the Nyquist velocity of an axial flow, v_N_ = λ·PRF/4 (Supplementary Fig. S2). Two neighboring vessels with the same flow direction share one channel and give a single line (Fig. 1c, g). With opposite flows, each vessel gives its own line in its own channel (Fig. 1c, h).

The model makes five predictions (Fig. 1d–h). (P1) The line follows the vessel width, about half of it, whereas PD keeps the width of the PSF. (P2) It narrows as the SNR increases. (P3) It improves with the number of independent speckle realizations, i.e. with faster flows and longer acquisitions. (P4) DREAM separates vessels with the same flow direction only slightly better than PD. (P5) It separates vessels with opposite flows much better, except for flows within about 10° of the lateral axis and near v_N_. Both exceptions follow from the Doppler equation (Supplementary Fig. S2).

## 3. Materials and methods

### 3.1. DREAM pipeline

Fig. 2 shows the DREAM pipeline and the image obtained at each step on an in vivo acquisition. The simulations and the DREAM processing were implemented in Python (NumPy, SciPy and PyTorch, GPU-accelerated).

**Figure 2:**
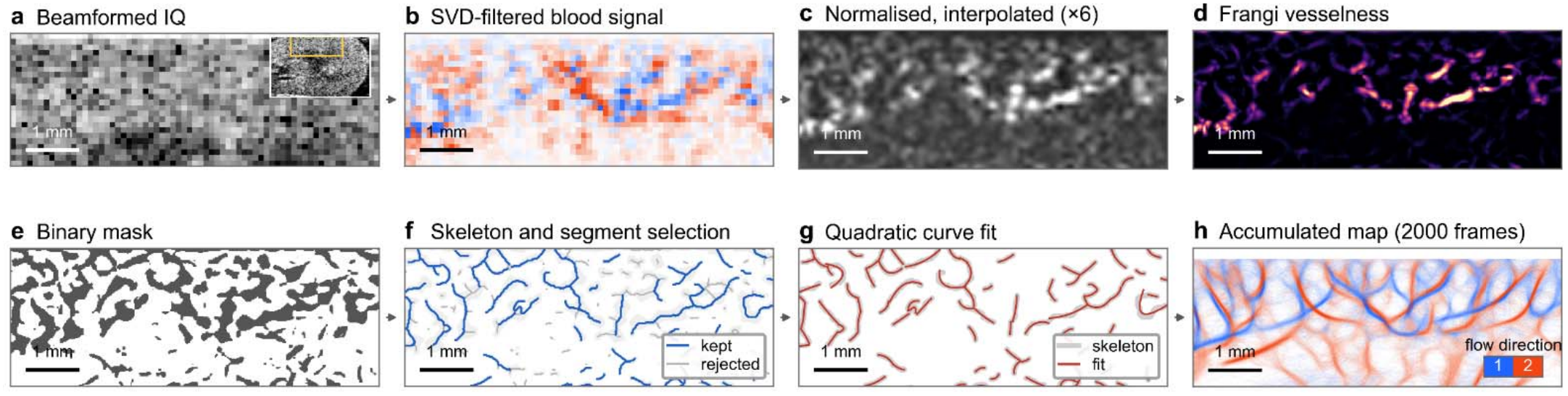
DREAM processing pipeline, illustrated on one frame of a contrast-free acquisition of a rat kidney (cortical region of 2.6 × 6.8 mm). (a) Beamformed IQ data. (b) Blood signal after SVD clutter filtering (singular components 31 to 300 of each block of 400 frames), separated into its two flow directions (blue and red). (c) Signal of one flow direction after local normalization, temporal filtering and interpolation. (d) Frangi vesselness of (c). (e) Binary mask of the pixels above the vesselness threshold. (f) Skeleton of the mask, split into segments kept (blue) or rejected as too short (grey). (g) Kept segment (grey) fitted with one quadratic polynomial and resampled (red). (h) Curves accumulated over 2000 frames.

#### 3.1.1. Ultrasound images

The raw data were beamformed (Fig. 2a) with a conventional delay-and-sum algorithm as in Heiles et al. (2022), and the images of each set of tilted plane waves were coherently compounded.

#### 3.1.2. Directional motion extraction

The directional motion toward and away from the probe is separated (Fig. 2b). For each pixel, the slow-time signal is Fourier-transformed. Positive Doppler frequencies correspond to motion toward the probe and negative frequencies to motion away from it. Two directional data sets are reconstructed by inverse Fourier transform of the two halves of the spectrum, the zero-frequency bin being discarded. Separating the two Doppler signs is common in ultrafast Doppler, usually after clutter filtering (Macé et al., 2011). Here it is performed before the SVD filter, so that the signals of counter-flowing vessels do not interfere in the SVD and the ridges of each direction are detected separately.

#### 3.1.3. Blood signal enhancement

The tissue signal is then removed from each directional data set separately by singular value decomposition (SVD) (Baranger et al., 2018; Ledoux et al., 1997) (Fig. 2b). The frames of each block are arranged as a Casorati matrix of size (N_z_·N_x_) × N_t_, with N_z_ axial samples, N_x_ lateral lines and N_t_ frames. Its first singular components, which carry the tissue, and those beyond the 300^th^ are discarded (Table 1). The lower cut-off was chosen for each data set from the parametric study on the rat kidney (Supplementary Fig. S1), where values between 15 and 30 (blocks of 400 frames) gave similar results.

**Table 1:**
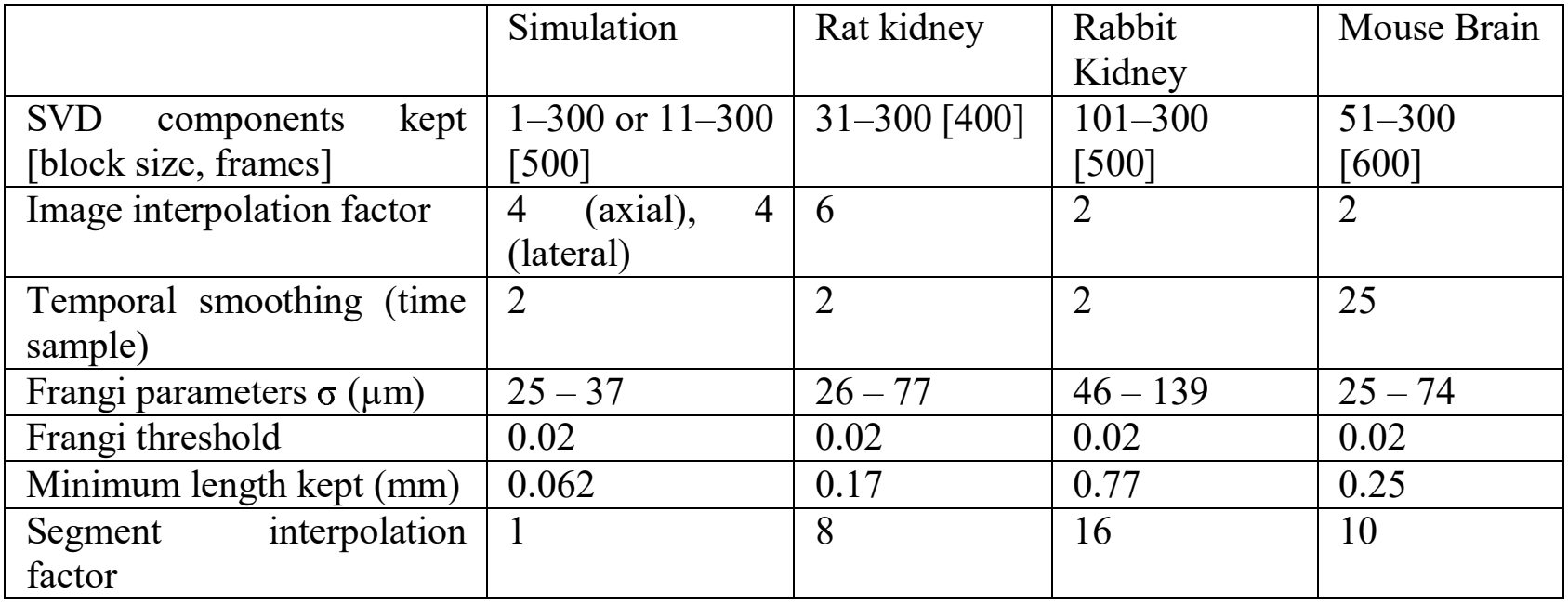
DREAM parameters.

|  | Simulation | Rat kidney | Rabbit Kidney | Mouse Brain |
|---|---|---|---|---|
| SVD components kept [block size, frames] | 1–300 or 11–300 [500] | 31–300 [400] | 101–300 [500] | 51–300 [600] |
| Image interpolation factor | 4 (axial), 4 (lateral) | 6 | 2 | 2 |
| Temporal smoothing (time sample) | 2 | 2 | 2 | 25 |
| Frangi parameters σ (µm) | 25 – 37 | 26 – 77 | 46 – 139 | 25 – 74 |
| Frangi threshold | 0.02 | 0.02 | 0.02 | 0.02 |
| Minimum length kept (mm) | 0.062 | 0.17 | 0.77 | 0.25 |
| Segment interpolation factor | 1 | 8 | 16 | 10 |

#### 3.1.4. Blood vessel detection

The ridges are then detected in each frame and each direction, in four steps. First, the envelope is normalized locally (Fig. 2c). Its local mean is subtracted and the result is divided by its local standard deviation, both estimated with a Gaussian kernel (σ = 5 pixels), then rescaled to [0, 1]. A single threshold then applies to vessels of all sizes and depths. Second, the frames are averaged over 2 consecutive frames, or 25 for the microbubble bolus of the mouse brain, and interpolated with a bicubic kernel (Table 1). Third, a Frangi vesselness filter (Frangi et al., 1998) keeps the elongated structures and discards the speckle grains that are not vessel-like (Fig. 2d), and a threshold removes the faintest background (Fig. 2e). Fourth, the mask is thinned into a one-pixel-wide skeleton (Lam et al., 1992; Wagner, 2020), split into segments between end points and junctions. Segments shorter than a minimum length are rejected (Fig. 2f), and each kept segment is fitted with one quadratic polynomial and resampled (Fig. 2g). The parameters of these steps (Table 1) were set empirically from the parametric study on the rat kidney (Supplementary Fig. S1), and adapted to the pixel size of each data set.

#### 3.1.5. Blood vessel reconstruction

Finally, the fitted curves of all frames are accumulated separately for each flow direction (Fig. 2h), and each curve point adds one count to the pixel of the final grid in which it falls, whatever the local power of the blood signal. Subtracting the two directional maps gives a signed DREAM image, comparable to directional PD. All maps are displayed with the same rendering (Section 3.4).

#### 3.1.6. SURE-like and power Doppler implementations

For the comparison with local maxima, we kept the processing of DREAM and replaced only the ridge extraction by the detection of local maxima used in SURE (Jensen et al., 2024). The frames were prepared as for DREAM, with the same directional separation, SVD filter, local normalization and interpolation. Each frame was then smoothed with a moving average over two beamforming pixels, and its 3 × 3 local maxima above a threshold (0.10 for the rat, 0.4 for the rabbit) were accumulated on the final grid of DREAM (Fig. 6b, f). In Fig. 6c and 6g, these maps are smoothed with a Gaussian kernel of standard deviation 0.046 λ axially and 0.185 λ laterally. PD was computed as the sum over the frames of the squared envelope of each interpolated directional data set. Directional PD consists of these two maps, displayed like DREAM. PD is their sum, and the signed directional PD their difference. No motion compensation was applied for any method.

### 3.2. Simulations

We tested the five predictions on simulated pairs of parallel tubes (Fig. 1d–h). RF data were simulated with SIMUS (Cigier et al., 2022; Garcia, 2022), for an L11-5v probe at 7.6 MHz (λ = 203 µm) and four plane waves (−7°, −1°, 1° and 7°) at 600 Hz for 4 s. Six pairs of vertical tubes, 4 mm long, carried opposite flows (maximum 15 mm/s). Their spacing ranged from 25 to 811 µm, and their diameter from 25 to 405 µm. The IQ data were beamformed on a λ/2 grid. For the tests of the SNR and of the number of frames, noise filtered by the PSF was added after beamforming to the tubes of 25 µm, with the SNR defined as blood power on the tube axes over noise power. For P4, the two direction channels were added back before DREAM, so that the two tubes of a pair shared one channel, as two vessels with the same flow. DREAM used the setting of the realistic simulation scaled to the wavelength (Table 1), on a λ/16 grid.

The realistic simulation reproduces the geometry of the PALA in silico flow data set (Heiles et al., 2022): eleven tubes with known centerlines, diameters (5 to 296 µm) and Poiseuille velocity profiles, including a horseshoe loop (49 µm), two pairs of 10-µm canals diverging from 0 to 2.4λ (one parallel and one perpendicular to the probe) and two large crossing vessels (Main 1 and Main 2, 296 and 197 µm). Instead of isolated microbubbles, the tubes were filled with dense blood scatterers (mean distance λ/6) with random Gaussian amplitudes, moving at a constant flow. These amplitudes represent local fluctuations of the blood scattering, not individual cells. Tissue scatterers of the same density filled the rest of the field, with a rigid sinusoidal motion of 10 µm axially and 5 µm laterally (period 1 s) shared by the tubes. To measure the separation of vessels with opposite flows in the same simulation without changing it, a copy of the vertical canal pair was added to the right of the original one, with the flow of its second canal reversed. RF data were simulated with a GPU implementation of SIMUS (Cigier et al., 2022; Garcia, 2022) for the PALA probe (128 elements, pitch 0.11 mm, 15.625 MHz, λ = 98.6 µm) and three plane waves (−4.76°, 0°, 4.76°, as in the PALA simulations), at 1 kHz for 3 s, with velocities scaled by 0.1 (maximum 15 mm/s) to avoid Doppler aliasing. White Gaussian noise was added to the RF signal of each element, and the IQ data were beamformed on a grid of λ/4 × λ/4. Blood, tissue and noise were simulated separately and mixed at a controlled SNR and tissue-to-blood ratio (60 dB). All methods were applied on the same isotropic grid with SVD blocks of 500 frames (Table 1).

### 3.3. Experimental setup

#### 3.3.1. In vivo rat kidney data set

The rat kidney data come from the PALA data set (Heiles et al., 2022), where the animal preparation, the ethical approval and the acquisition are described.

The data were acquired with a Verasonics Vantage 256 scanner (Verasonics, Inc., Kirkland, WA, USA) and a 15 MHz linear probe (Vermon, Tours, France, 0.1 mm pitch, elevation focus 8 mm) (Heiles et al., 2022), with 3 tilted plane waves (−3°, 0°, 3°) at 1000 Hz. The first 2000 frames (2 s, 5 blocks of 400 frames), acquired before the microbubble injection, were beamformed on a grid of one wavelength (0.10 mm). The ULM reference was obtained from a separate acquisition of the same kidney with SonoVue microbubbles (4 min). The microbubbles were localized and tracked, and the sign of the axial velocity of each track gave its flow direction. These tracks also showed which direction channel carries the flow toward the probe in these data.

#### 3.3.2. In vivo rabbit kidney data set

The rabbit kidney data were acquired at Imperial College London (Department of Bioengineering). The experiment complied with the Animals (Scientific Procedures) Act 1986 and was approved by the Animal Welfare and Ethical Review Body of Imperial College London. A male New Zealand White rabbit (20 weeks, 3.14 kg) was anaesthetized with medetomidine and ketamine and ventilated, and its left kidney was imaged transcutaneously (Smith et al., 2025).

The kidney was imaged with a GE L3-12D linear array (256 elements, 0.2 mm pitch, 5 mm elevation aperture, elevation focus at 22 mm) connected to a Verasonics research scanner, transmitting at 5 MHz with 10 tilted plane waves between −10° and 10°, at a compounded frame rate of 300 Hz. The data were beamformed on a grid of 0.099 mm (lateral) × 0.062 mm (axial), i.e. 0.32λ × 0.20λ at 5 MHz. 1500 frames (5 s) were processed in 3 blocks of 500 frames.

#### 3.3.3. In vivo mouse brain data set

Unlike the kidney data sets, the mouse brain data were acquired with a contrast agent. DREAM was designed for contrast-free imaging, but transcranial imaging remains limited by the attenuation and aberration of the skull, and contrast agents are still required to image the brain microvasculature through the skull (Denis et al., 2025; Lowerison et al., 2024). This data set was used to address a second question: whether DREAM, which does not require isolated scatterers, can exploit the first seconds after a bolus injection, when ULM tracks are still few.

The mouse brain data are mouse 36, acquisition 1, of the open ULMShare dataset (Rauby et al., 2026a, 2026b), previously described in Ghigo et al. (2024). A female C57BL/6J mouse (48 days, 24 g) was imaged transcranially under 1.5–2% isoflurane with an L22-14v probe (15.625 MHz) connected to a Verasonics Vantage 256 system, with 11 tilted plane waves (−5° to 5°) at a compounded frame rate of 1000 Hz, after a bolus injection of microbubbles in the tail vein (4 μL/g, 1:10 dilution). The acquisition consists of 400 buffers of 600 frames. DREAM, directional Power Doppler and Power Doppler were computed from the first five buffers (3000 frames, 3 s), with one SVD block per buffer, on a 0.049 mm (λ/2) isotropic grid of 141 × 260 pixels. ULM maps were computed from the microbubble tracks of the dataset, over the same 3000 frames or over the whole acquisition.

### 3.4. Metrics

In simulation, the separation of the diverging canals was measured with the gap criterion of PALA (Heiles et al., 2022). After subtraction of the background level of the map, a profile across a canal pair, one every 0.2λ along it, showed a gap when it fell below 3% of the maximum of the merged canals between them. The separation was the true distance between the canals beyond which all profiles showed a gap. The width of each tube was measured as the full width at half maximum (FWHM) of its mean profile in linear scale, as in Huang et al. (2021). For the parallel tubes (Fig. 1g, h), the separation was measured on the mean profile, with the gap criterion of PALA and with the Rayleigh criterion for a rectangular aperture (a dip of at least 19% between the two lines, relative to the smaller peak).

ULM served as the in vivo reference. The similarity of DREAM, local maxima detection, and PD with ULM was measured by the Pearson correlation. The maps were resampled on a common grid, and the correlation was computed on a cortical region of interest (bottom cortex). Vessel widths were measured as the FWHM of normalized profiles drawn across vessels (Figs. 4 and 5), after Gaussian smoothing (σ = 0.1λ). These profiles were taken in linear scale.

**Figure 3:**
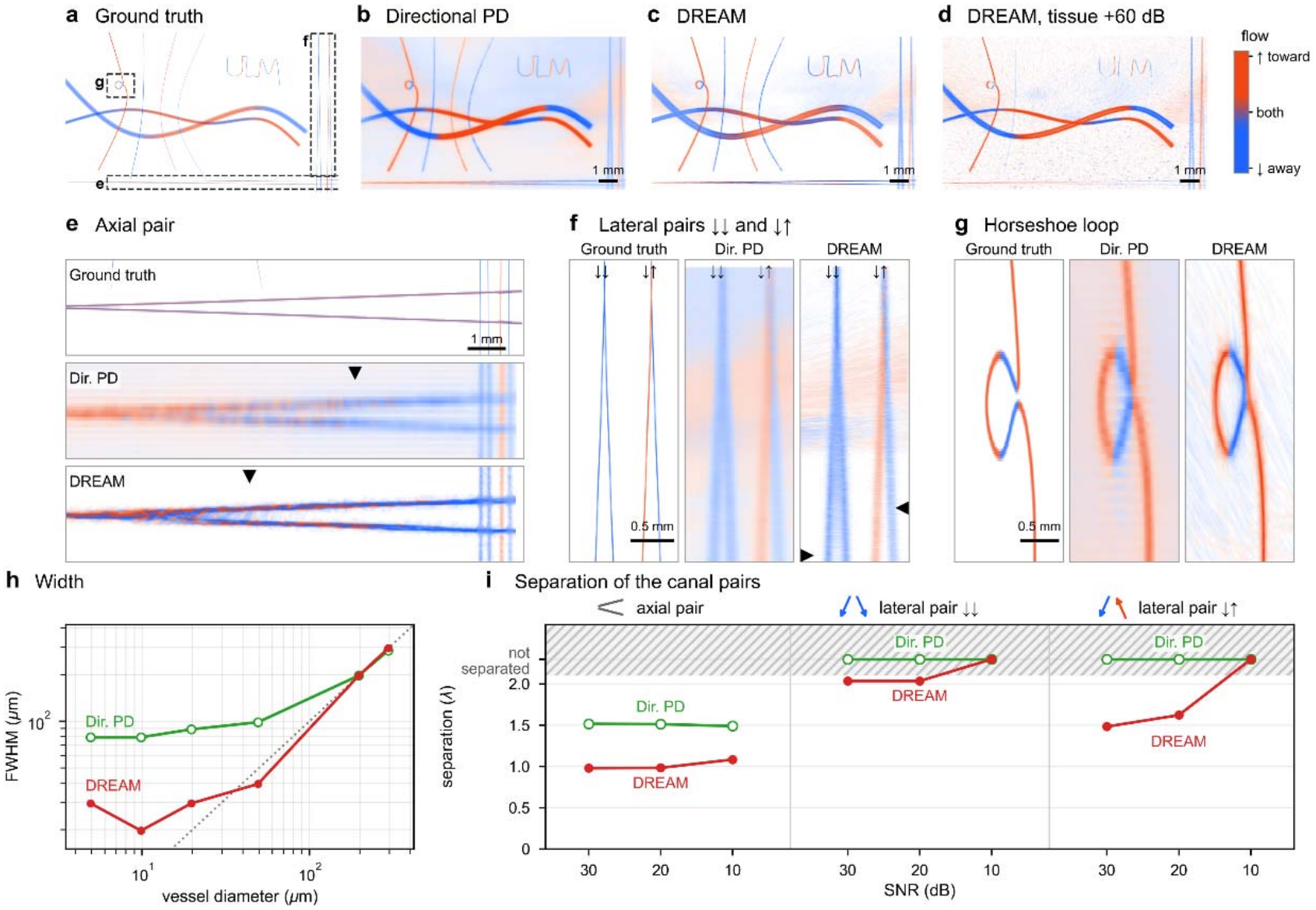
Realistic simulation of the PALA geometry with a copy of the vertical canal pair with opposite flows (↓↑) added to the right of the original pair (↓↓): (a) ground truth with the true flow direction of each vessel, (b) directional Power Doppler, (c) DREAM (SNR 20 dB) and (d) DREAM with a moving tissue 60 dB above the blood. (e–g) Zooms on the axial canal pair (flow perpendicular to the beam), the lateral pairs and the horseshoe loop (boxes in a). The dark triangles indicate the separation limit according to the PALA gap criterion, and are absent when the pair is not separated. (h) FWHM versus diameter (dotted: FWHM = diameter). (i) Separation versus SNR for the axial pair and the lateral pairs with the same (↓↓) or opposite (↓↑) flows. Hatched band: not separated.

**Figure 4:**
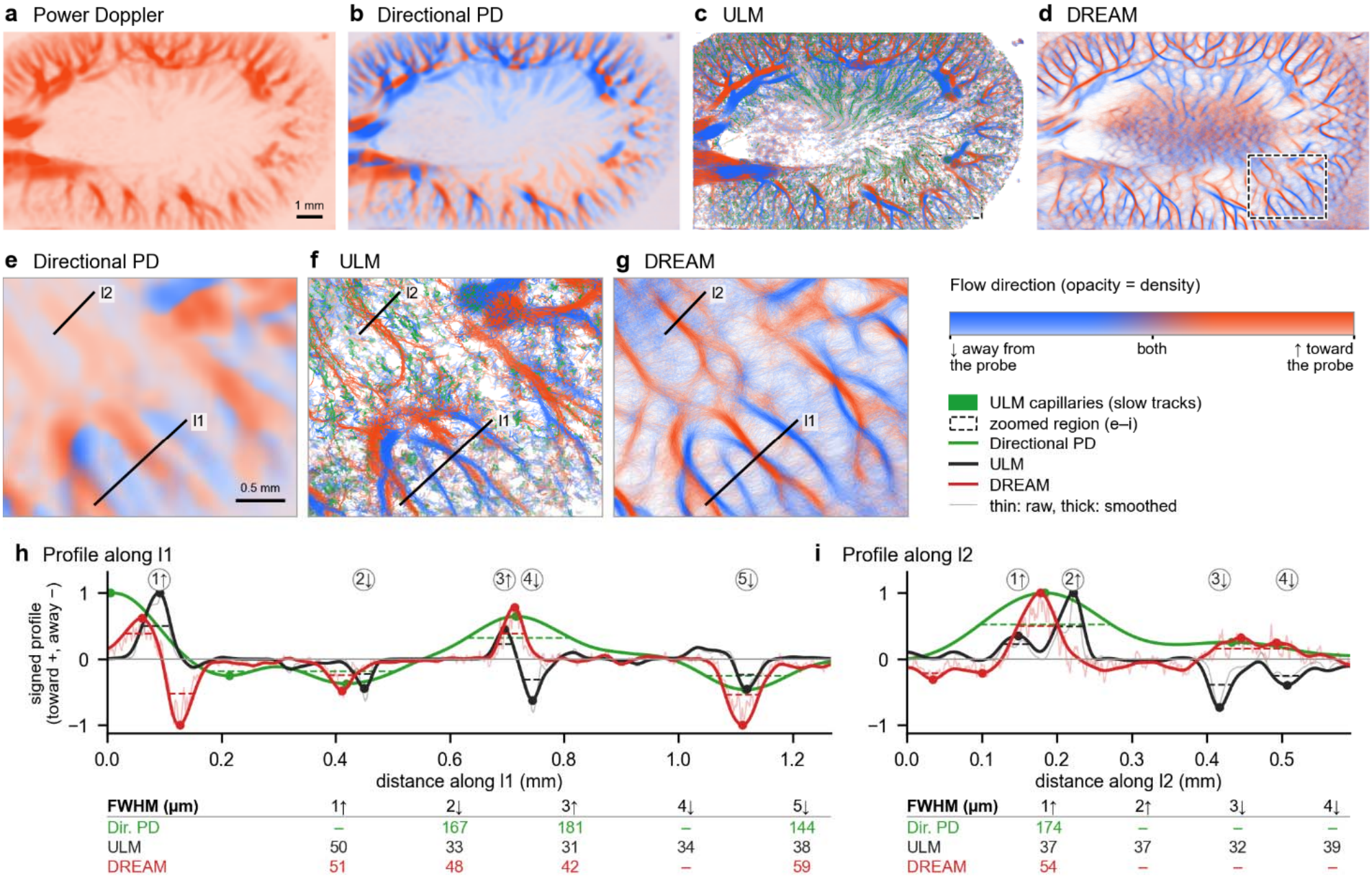
Rat kidney. Power Doppler (PD), directional PD and DREAM were computed from the same 2 s of contrast-free data, and ULM from a separate acquisition with microbubbles (4 min). Whole kidney with (a) PD, (b) directional PD, (c) the ULM tracks, where the capillaries are green, and (d) DREAM. The dashed boxes mark the cortical region shown with (e) directional PD, (f) ULM and (g) DREAM, with the lines l1 and l2. (h, i) Profiles along l1 and l2, positive where the flow is toward the probe and negative where it is away from it. Thin lines are raw and thick lines are smoothed. The numbered circles mark the vessels detected by ULM, and their arrow gives the flow direction (↑ toward the probe, ↓ away from it). The tables give the FWHM of each vessel, and a dash means that the method shows no peak with the same flow direction.

**Figure 5:**
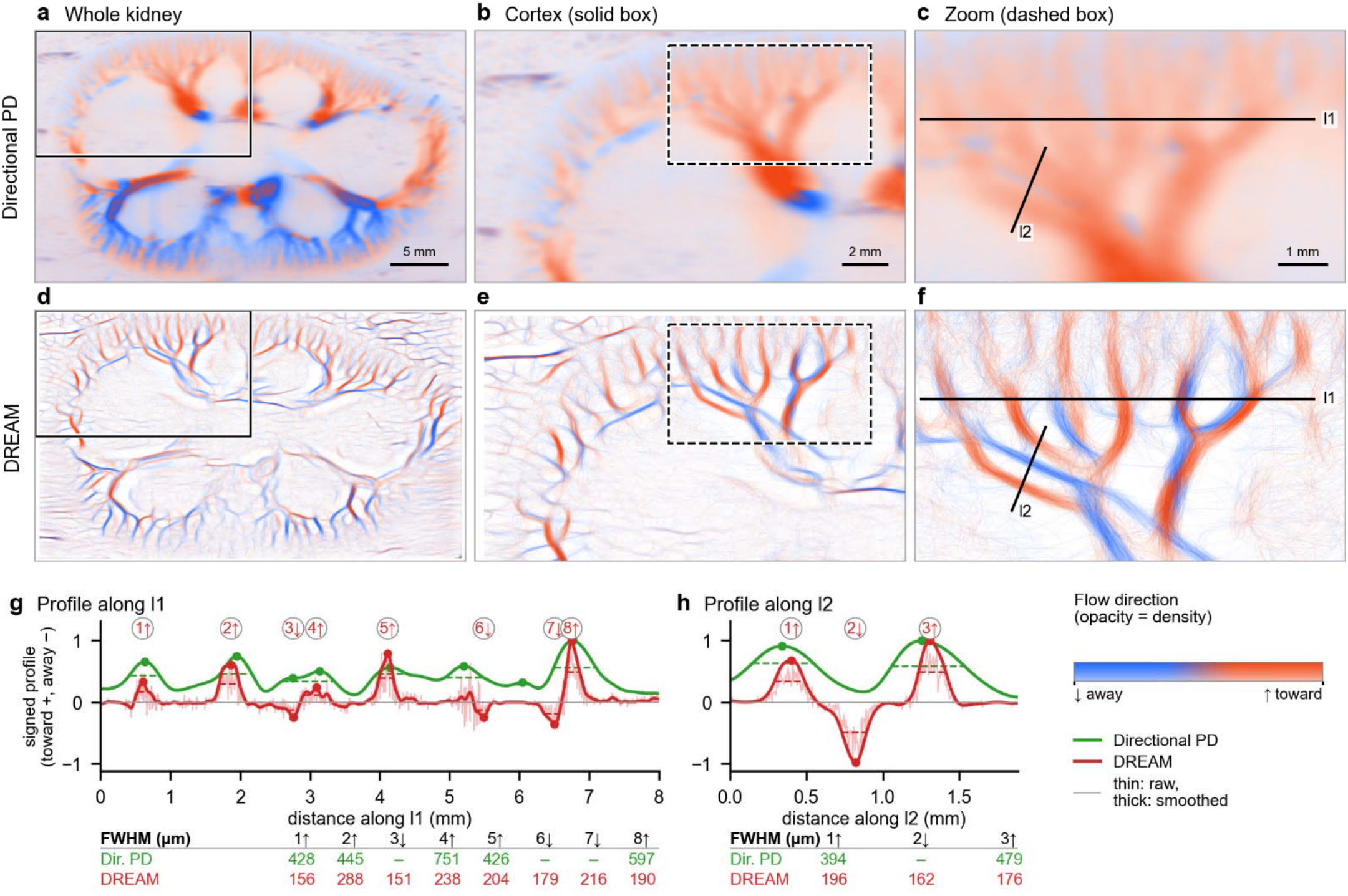
Rabbit kidney (5 MHz, λ = 308 µm, 5 s of contrast-free data). Directional Power Doppler (a–c) and DREAM (d–f) of the whole kidney, of its cortex (solid box) and of a zoom (dashed box) with the lines l1 and l2. (g, h) Profiles along l1 and l2, signed by the flow direction (positive: toward the probe). Thin lines: raw, thick lines: smoothed. Numbered circles: DREAM peaks, with their flow direction. Tables: FWHM of each peak and of the directional PD lobe with the same flow direction (–: none).

All maps were displayed with the same rendering (key in Fig. 3). The total density of the two flow directions, normalized and clipped to 1, set the opacity of each pixel. Pixels were blue where the flow away from the probe dominates and red where the flow toward the probe dominates, with a short transition between the two colors where both directions have similar densities. Power Doppler, which has no flow direction, is shown with the color of positive values. In the rat kidney, ULM is shown as tracks drawn in the same colors, with the slow capillary tracks in green. Zooms are displayed with the same normalization as the whole map.

## 4. Results

### 4.1. Comparison with power Doppler, ULM and a SURE-like detection

Fig. 3 compares the ground truth with directional PD and DREAM. Directional PD shows the thin vessels with the width of the PSF and merges the diverging canals over most of their length (Fig. 3b, e, f). DREAM shows narrow, continuous lines, including the horseshoe loop (Fig. 3c, g). At 20 dB, the vessels of 5 to 49 µm appeared as lines of 20 to 39 µm instead of 79 to 99 µm in directional PD, and the two large vessels (296 and 197 µm), wider than the PSF, kept their true diameter (Fig. 3h). DREAM separated the axial pair from 0.98λ (1.51λ for directional PD) and the lateral pair from 2.04λ, a pair that directional PD did not separate over its length (Fig. 3i). The two canals with opposite flows appeared side by side in blue and red well before their summed profile showed a gap, from 1.62λ, while directional PD showed none (Fig. 3f). Even with a moving tissue 60 dB above the blood, the large vessels, the horseshoe loop and the lateral canals remained visible (Fig. 3d).

In the rat kidney (Fig. 4), PD gives a blurred view of blood flow (Fig. 4a), and directional PD separates the two flow directions without resolving individual vessels (Fig. 4b, e). With the same 2 s of contrast-free data, DREAM reveals the arborescence of the cortical vessels, with the same geometry and the same flow directions as the ULM tracks (Fig. 4). The DREAM map was also the most correlated with the ULM map (0.31 for directional PD, 0.37 for local maxima and 0.49 for DREAM). Along the line l1, which crosses five vessels detected by ULM (Fig. 4h), DREAM shows a narrow peak at four of them, slightly wider than in ULM and about three times narrower than the lobes of directional PD. DREAM processed these 2 s of beamformed data in 26 s on one NVIDIA RTX 4090 GPU.

In the rabbit kidney, imaged at 5 MHz (λ = 308 µm, 5 s of contrast-free data, Fig. 5), DREAM shows the branches of the cortex around the renal pyramids as thin lines, where directional PD shows broad trunks (Fig. 5a, b, d, e). It separates interleaved branches with opposite flows, which directional PD merges into a few wide lobes of a single color (Fig. 5c, f). Along l1, DREAM shows eight narrow peaks in both flow directions (Fig. 5g).

On the same data, we also accumulated the local maxima of each frame, the detection step of SURE, instead of the ridges (Fig. 6). In the rat cortex, the local maxima outlined the main vessels as dotted lines among scattered detections (Fig. 6b). In the rabbit kidney, they showed the same main branches as DREAM, with the same flow directions (Fig. 6f, h). Once smoothed, these maps showed the vessels as grainy bands on a noisy background (Fig. 6c, g), whereas DREAM showed them as thin continuous lines (Fig. 6d, h).

**Figure 6:**
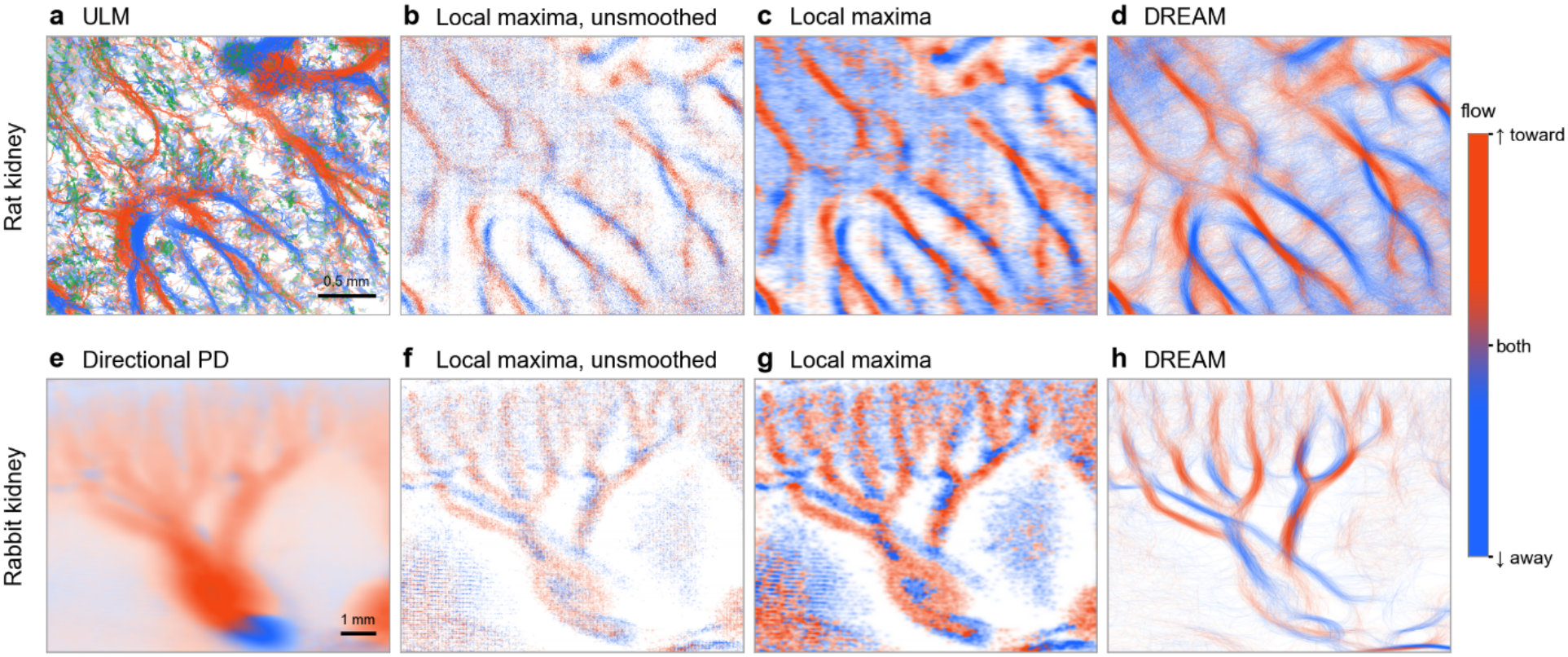
Local maxima and DREAM on the same contrast-free data. Rat kidney, cortical region of Fig. 4: (a) ULM tracks (separate acquisition with microbubbles), (b) Local maxima of each frame, the detection step of SURE, (c) the same map smoothed with a Gaussian kernel and (d) DREAM. Rabbit kidney, region around the zoom of Fig. 5: (e) directional Power Doppler, (f) local maxima detected after the same preprocessing as DREAM, (g) the same map smoothed and (h) DREAM.

With a contrast agent, in the mouse brain (Fig. 7), DREAM computed from the first 3 s of a bolus showed the penetrating cortical vessels and their alternating flow directions. These vessels are also seen in the ULM map of the whole acquisition (4 min) and appear as broad bands in PD and directional PD. ULM computed from the same 3 s showed only fragments of the large vessels (Supplementary Fig. S4).

**Figure 7:**
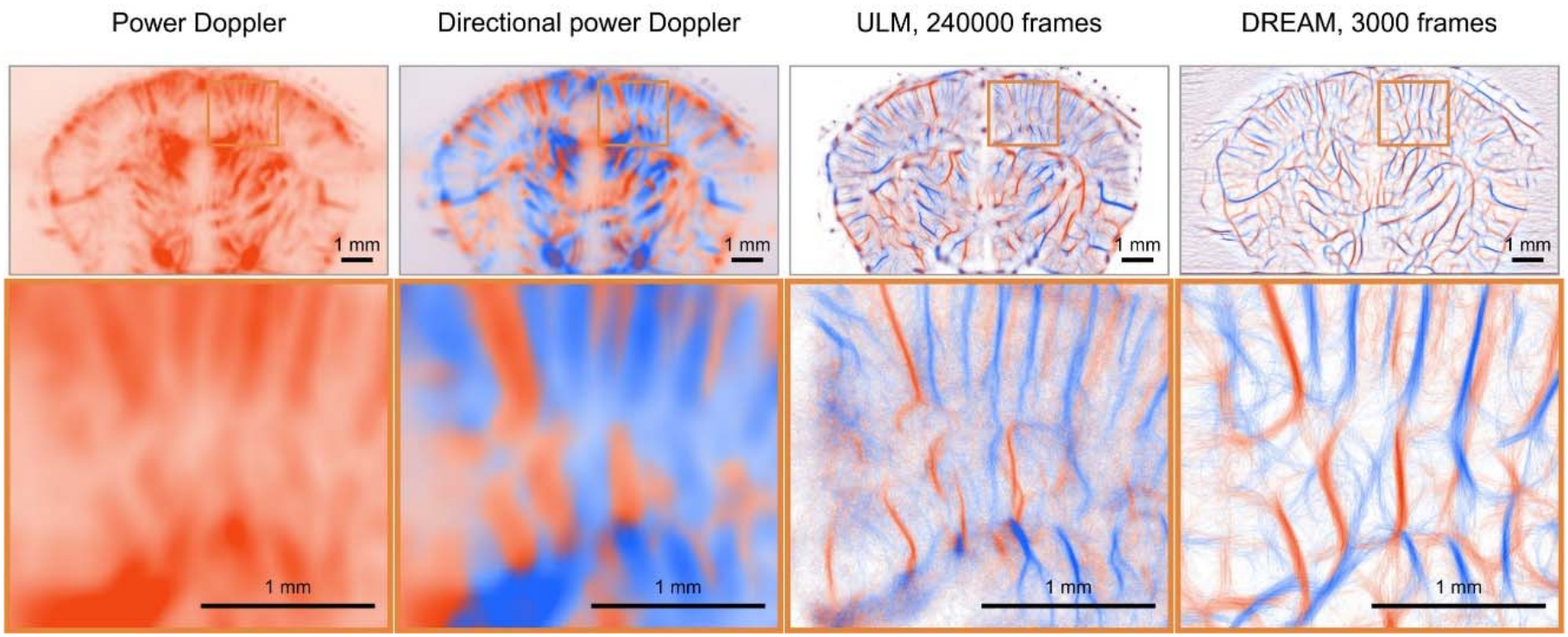
Mouse brain, coronal plane (ULMShare, mouse 36), contrast-enhanced acquisition: Power Doppler, directional Power Doppler, ULM over the whole acquisition (4 min, reference) and DREAM computed from the first 3 s of the bolus. Top: whole brain, bottom: dorsal cortex (orange boxes). All maps are placed in millimeters on the same field of view. Power Doppler is shown with the color of positive values. ULM over the same 3 s as DREAM: Supplementary Fig. S4.

### 4.2. From the model predictions to the in vivo data

The simulated tubes isolated the effect of each factor on the DREAM line, and the realistic simulation and the kidneys showed the same effects.

#### Width (P1)

The line widened with the tube diameter, with the trend of the model (Fig. 1d). In the realistic simulation, the two large vessels (296 and 197 µm), wider than the PSF, kept their true diameter, while the thinner ones gave lines narrower than the PSF (Fig. 3h). In the rat kidney, the DREAM peaks along l1 were 42 to 59 µm wide, close to the 31 to 50 µm of ULM and far from the 144 to 181 µm of directional PD (Fig. 4h).

#### SNR (P2)

The line narrowed as the SNR increased (Fig. 1e). The realistic simulation shows the consequence for the separation of the canals (Section 4.3).

#### Acquisition time (P3)

The position of the line became more precise with the number of frames (Fig. 1f). In the rat kidney, the main vessels were visible after 0.5 s, and 90% of the final vessel map was filled after 0.75 s (Supplementary Fig. S3).

#### Same flow direction (P4)

For two tubes 1λ apart, the dip between the two lines was 11% with PD and 24% with DREAM (Fig. 1g). This small gain is the main limit of DREAM in vivo (Section 4.3).

#### Opposite flows (P5)

With the Rayleigh criterion, two tubes became separated between 1λ and 2λ with PD, and already between 0.125λ and 0.25λ with DREAM (Fig. 1h). In the rabbit kidney, DREAM showed along l2 a vessel with the opposite flow between two parallel vessels, which does not appear in the profile of directional PD (Fig. 5h).

### 4.3. Operating range of DREAM

The model also predicts when DREAM degrades. A low SNR widens the line (Fig. 1e), and even at high SNR its width cannot fall below 0.11λ, about two pixels of the final grid (Fig. 1d, e). At 10 dB, in the realistic simulation, DREAM still separated the axial pair, but no longer the lateral pairs (Fig. 3i). With the moving tissue, the single vessels of 5 to 20 µm faded (Fig. 3d). In vivo, ridges without a counterpart in the ULM map also appeared in the medulla of the rat kidney (Fig. 4d), in the deep regions of the mouse brain and, as horizontal stripes, outside the brain (Fig. 7). Too few independent speckle realizations, i.e. a slow flow or a short acquisition, make the position of the line imprecise (Fig. 1f). The 2 s of the rat kidney were enough for the main vessels (Section 4.2), but the capillaries, whose flow is slow (green in the ULM map, Fig. 4c, f), do not appear in DREAM. Two close vessels with the same flow direction share one channel and remain a single line (P4, Fig. 1c, g). Along l2 in the rat kidney, vessels 1 and 2, seen separately by ULM, gave a single DREAM peak, and vessels 3 and 4 gave no DREAM peak with their flow direction (Fig. 4i). Even with opposite flows, the gap of PALA between two vessels along the beam appears late (Fig. 3i). Their speckle grains are wider across the vessel than along it, so that the vesselness filter also finds short ridges across the vessel, which leave a faint signal between the lines, above the 3% of this criterion. In the mouse cortex, faint bridges also linked neighboring vessels where the ULM map shows no vessel between them (Fig. 7). For flows within about 10° of the lateral axis, part of the Doppler energy falls in the wrong direction channel (25% at 5° and 9% at 10° in the model, Supplementary Fig. S2b), and the color of these vessels is mixed, as for the axial canal pair of the realistic simulation, whose flow is lateral (Fig. 3e). Two vessels with opposite flows mix when their axial velocity approaches the Nyquist velocity limit, and exchange their colors beyond it (Supplementary Fig. S2b).

## 5. Discussion

In this study, we introduced DREAM, a method that maps small vessels from a few seconds of high-frame-rate data, with or without contrast agent. Each Doppler frame blurs a small vessel to the width of the PSF, but it also tells where the vessel is, because the ridge of the blood signal fluctuates around its axis. By accumulating these ridges instead of the power of the frames, DREAM keeps the position of the vessels but loses the amplitude of the signal. Small vessels are therefore not attenuated, but DREAM measures neither blood volume nor echogenicity. The ridge also limits the separation of close vessels, which share one ridge and remain a single line when their flows have the same direction.

Although the simulations predict only a modest gain in separation for vessels with the same flow direction, DREAM looked much better than PD in vivo. Its lines are narrow, and each vessel gives one ridge per frame whatever its size, which probably makes the vessel tree readable even where the separation does not improve. Many neighboring vessels also carry opposite flows, as the interleaved branches of the rabbit kidney (Fig. 5), and DREAM separates them much better than PD (P5).

DREAM is a compromise between PD and ULM, and not a super-resolution method. It needs only a few seconds of contrast-free data and a sufficient SNR. ULM needs microbubbles and minutes of acquisition, but resolves vessels far below the wavelength, down to the capillaries (green in Fig. 4c, f). DREAM does not detect these capillaries, probably because their blood flows slowly and their echo is weak. The correlation with ULM should be read with care, because it compares intensities. Like the ULM density, PD grows with the amount of blood in each pixel. This measure therefore favors PD over DREAM, which nevertheless correlated best with ULM in the rat kidney.

Among the contrast-free methods, SURE also uses the blood signal, but it keeps only the local maxima of each frame instead of connected ridges. SURE was developed with motion compensation (Jensen et al., 2024; Naji et al., 2025). Our comparison uses only its detection step, the local maxima of each frame (Jensen et al., 2024), on the data prepared for DREAM and without motion compensation. The rabbit acquisition used here has been processed with SURE in Naji et al. (2024b). The maps of Fig. 6 should therefore not be taken as representative of SURE. Two other approaches act at different stages, NSI (Kou et al., 2024, 2026) on the beamforming and sparse deconvolution (Zhang et al., 2026) on the accumulated PD image, and could be combined with DREAM, which acts at the detection stage, on the envelope of each frame.

Among deep-learning methods, a network trained with a perceptual loss enhances Doppler images integrated over a short time, mainly by reducing their background noise (Blons et al., 2023). Trained on unpaired PD and ULM images, another network can translate a PD image into a ULM-like image in about 13 ms (Lin et al., 2026). It needs ULM images for training, however. DREAM needs no training data, and each of its lines comes from ridges detected in the data under analysis.

Accumulating connected structures rather than isolated detections is related to the tracking-before-localization workflow proposed for ULM (Leconte et al., 2025), although DREAM does not localize individual scatterers. Doppler frequency spatial analysis also combines many pixels of an ultrafast Doppler acquisition, but it yields a Doppler spectrum over time and no map of the vessels (Osmanski et al., 2014). Because it does not need isolated scatterers, DREAM applies both to the dense blood signal and to a microbubble bolus. In the mouse brain, it showed the cortical vessels from the first 3 s of a bolus (Fig. 7). Comparing the two methods over the same 3 s is not fair to ULM, which builds a complete map over minutes, but it suggests that DREAM could serve as a pre-processing step for ULM.

This study has several limitations. First, the parameters of DREAM (SVD cut-off, interpolation factors, vesselness thresholds and minimum segment length) were chosen empirically from a parametric study on the rat kidney, and had to be adapted to the pixel size of each data set. A systematic or adaptive selection would improve the robustness across organs and probes. DREAM can also be used without the vesselness filter, but the threshold on the envelope must then be chosen very precisely. Second, no motion compensation was applied, but the exposed rat kidney was mechanically stabilized, and the acquisitions of 2 s were short enough to limit the effect of respiratory motion. Organs with larger physiological motion, such as the heart or the liver, will require a rigid or non-rigid registration before the SVD filter and the ridge detection. Third, the accumulated ridges were assumed to be centered on the lumen, as in our simulations, where the scatterers were randomly placed in the tubes. In vivo, the erythrocytes migrate toward the vessel axis and leave a cell-free layer near the wall (Secomb, 2017), which may make the line narrower than the lumen. Fourth, the model is a first-order description (vessels narrower than the PSF, Gaussian PSF, no clutter, ideal ridge). It predicts trends and orders of magnitude, while the realistic simulation and the in vivo data give the actual values. Fifth, DREAM can link neighboring vessels with faint bridges that are absent from the ULM map (Fig. 7). Finally, DREAM is currently limited to 2D images, but matrix or row-column arrays would allow its extension to 3D, and prospective studies in humans will be needed to assess its clinical value.

## 6. Conclusion

DREAM reduces the blood signal of each frame to connected ridges and accumulates them over a few seconds. Because the ridge fluctuates around the vessel axis from frame to frame, the accumulated line is narrower than the PSF, as predicted by a simple model and confirmed on simulated tubes and on a simulation with known ground truth. Since each vessel contributes one ridge per frame whatever its size and echogenicity, small vessels are not attenuated. The separation improves modestly for vessels with the same flow direction and much more for vessels with opposite flows, and the gain decreases at low SNR, for short acquisitions, for flows perpendicular to the beam and near the Nyquist velocity. Without contrast agent, 2 to 5 s of data were enough to turn the PD lobes of the rat and rabbit kidneys into narrow lines, and with a contrast agent, DREAM exploited the first seconds of a bolus in the mouse brain. DREAM therefore offers a compromise between PD and ULM, mapping small vessels within seconds, with or without contrast agent.

## Appendix A. Distribution of the ridge position across a vessel

We derive here Eqs. (2) and (3) of the main text, first without noise, with the notations of Section 2.2.

### A.1. Assumptions

We assume that:

1. the vessel is narrower than the PSF, i.e., |u_k_| ≪ σ_⊥_ for all red blood cells;

2. the amplitude PSF across the vessel is Gaussian,

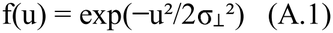

where σ_⊥_ is the width of the PSF across the vessel (its lateral width for a vessel parallel to the beam);

3. the echo amplitudes a_k_ are independent of each other and of the cell positions, with uniformly distributed phases, and the cell positions u_k_ are uniformly distributed over [−w/2, w/2];

4. the noise n(u) is independent of the blood signal and is white noise filtered by the PSF;

5. the axes of the PSF ellipse are aligned with the vessel;

6. the SNR is high, so that the noise on the axis is negligible compared with the blood signal.

### A.2. Position of the envelope maximum

Without noise and with the PSF ellipse aligned with the vessel (assumption 5), the beamformed signal across the vessel is [Eq. (1) with n = 0]

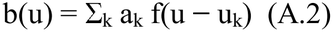

Under assumption 1, a first-order expansion in u_k_/σ_⊥_ gives

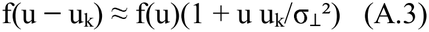

Substituting (A.3) into (A.2) yields

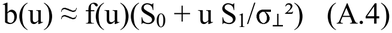

where S0 = Σ_k_ a_k_ is the signal on the axis and S1 = Σ_k_ a_k_ u_k_. The squared envelope is the product of two factors,

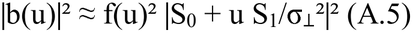

Near the axis, the first factor is f(u)² ≈ 1 − u²/σ_⊥_². The second factor is |S_0_|² + 2u Re[S_0_* S_1_]/σ_⊥_² + u²|S_1_|²/σ_⊥_□. Its last term is negligible, because |S_1_| ≪ σ_⊥_|S_0_| for a vessel narrower than the PSF (assumption 1). To second order in u, the product is then

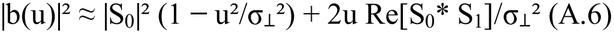

This is a parabola in u. Its first term is the envelope of a vessel centered on the axis, and its second term shifts the maximum to one side. The maximum is where the derivative vanishes,

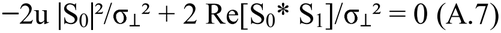

which gives u = Re[S_0_* S_1_]/|S_0_|². The position of the ridge is

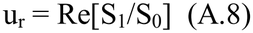

This is Eq. (2) without its noise term, in which σ_⊥_ cancels.

### A.3. Distribution over frames

Under assumption 3, S_0_ and S_1_ are sums of many independent terms with uniformly distributed phases and are, by the central limit theorem, zero-mean circular complex Gaussian variables. Their cross-covariance is

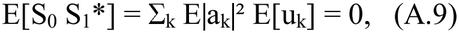

since the cells are distributed symmetrically about the axis. S_0_ and S_1_ are therefore independent. The ridge position u_r_ = Re[S_1_/S_0_] is the apparent center of the red blood cells, set by the interference of their echoes. Its distribution is the one derived by Delano (1953), a Student’s t-distribution with two degrees of freedom,

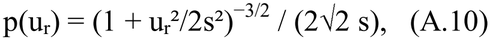

with

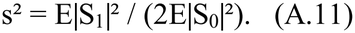

This distribution has tails that decrease as |u_r_|⁻³ and an infinite variance, so the accumulated line is characterized by its FWHM. The distribution is maximum on the axis, at u_r_ = 0. The FWHM is p(u_r_) = p(0)/2. From (A.10), this condition is 1 + ur²/2s² = 2^(2/3)^, which gives u_r_ = ±1.084 s, i.e.,

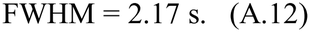

### A.4. Scale of the distribution

Under assumption 3,

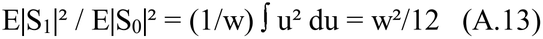

with the integral taken over [−w/2, w/2]. Without noise, substituting (A.13) into (A.11) gives s² = w²/24.

### A.5. Noise term

With noise, the signal (A.4) also contains the noise of Eq. (1), expanded around the axis as n(u) ≈ n_0_ + u n′, where n′ is the derivative of the noise across the vessel at u = 0. Neglecting n_0_ (assumption 6), the noise adds σ_⊥_² n′ to S_1_ in (A.4)–(A.8), so that

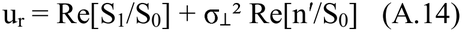

where the second term is the noise term of Eq. (2). Like S_0_ and S_1_, n′ is a zero-mean circular complex Gaussian variable, and it is independent of S_0_ and S_1_ (assumption 4). The sum S_1_ + σ_⊥_² n′ is therefore also a circular complex Gaussian variable independent of S_0_, and the result of Appendix A.3 holds with this sum in place of S_1_. The ridge position keeps the distribution (A.10), and E|S_1_|² becomes E|S_1_ + σ_⊥_² n′|² = E|S_1_|² + σ_⊥_□ E|n′|² in (A.11).

Under assumption 4, the autocorrelation of the noise across the vessel is R_n_(Δu) = σ_n_² exp(−Δu²/4σ_⊥_²), so that

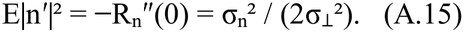

Substituting (A.13) and (A.15) into (A.11), with SNR = E|S_0_|²/σ_n_² the ratio of the blood power on the axis to the noise power, gives

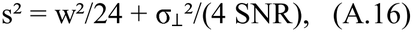

which is Eq. (3) of the main text. As w → 0, the FWHM tends to 1.08 σ_⊥_/√SNR. At low SNR, n_0_ is no longer negligible, and (A.16) only gives the trend.

## Data and code availability

The Python code implementing the DREAM pipeline and the simulations will be released in a public repository upon publication. The rat kidney and mouse brain data are public (PALA, doi: 10.5281/zenodo.4343435, ULMShare, doi: 10.20383/103.01822). The rabbit kidney data are available from the corresponding author upon reasonable request, subject to ethical approval constraints.

## CRediT authorship contribution statement

Corentin Alix: Formal analysis, Investigation, Methodology, Software, Visualization, Writing – review & editing. Jonathan Porée: Investigation, Resources, Writing – review & editing. Matthieu Toulemonde: Investigation, Writing – review & editing. Mengxing Tang: Resources, Writing – review & editing. Peter D. Weinberg: Resources, Writing – review & editing. Kai Riemer: Data curation, Investigation, Writing – review & editing. Romain Boulestreau: Writing – review & editing. Vincent Hingot: Resources, Writing – review & editing. Thierry Couffinhal: Writing – review & editing. Jean Provost: Resources, Writing – review & editing. Olivier Couture: Resources, Software, Writing – review & editing. Sébastien Salles: Conceptualization, Formal analysis, Funding acquisition, Investigation, Methodology, Project administration, Software, Supervision, Visualization, Writing – original draft, Writing – review & editing.

## Declaration of generative AI and AI-assisted technologies in the manuscript preparation process

During the preparation of this work, the authors used Claude (Anthropic) to rewrite parts of the text, to find references, and to write part of the code used for the simulations and the figures. After using this tool, the authors checked all the code, results and citations, reviewed and edited the content as needed, and take full responsibility for the content of the published article.

## References

Attwell, D., Buchan, A.M., Charpak, S., Lauritzen, M., MacVicar, B.A., Newman, E.A., 2010. Glial and neuronal control of brain blood flow. Nature 468, 232–243. 10.1038/nature09613

Baranger, J., Arnal, B., Perren, F., Baud, O., Tanter, M., Demene, C., 2018. Adaptive Spatiotemporal SVD Clutter Filtering for Ultrafast Doppler Imaging Using Similarity of Spatial Singular Vectors. IEEE Trans. Med. Imaging 37, 1574–1586. 10.1109/TMI.2018.2789499

Bar-Zion, A., Solomon, O., Tremblay-Darveau, C., Adam, D., Eldar, Y.C., 2018. SUSHI: Sparsity-Based Ultrasound Super-Resolution Hemodynamic Imaging. IEEE Trans. Ultrason. Ferroelectr. Freq. Control 65, 2365–2380. 10.1109/TUFFC.2018.2873380

Blons, M., Deffieux, T., Osmanski, B.-F., Tanter, M., Berthon, B., 2023. PerceptFlow: Real-Time Ultrafast Doppler Image Enhancement Using Deep Convolutional Neural Network and Perceptual Loss. Ultrasound Med. Biol. 49, 225–236. 10.1016/j.ultrasmedbio.2022.08.016

Christensen-Jeffries, K., Browning, R.J., Tang, M.-X., Dunsby, C., Eckersley, R.J., 2015. In Vivo Acoustic Super-Resolution and Super-Resolved Velocity Mapping Using Microbubbles. IEEE Trans. Med. Imaging 34, 433–440. 10.1109/TMI.2014.2359650

Cigier, A., Varray, F., Garcia, D., 2022. SIMUS: An open-source simulator for medical ultrasound imaging. Part II: Comparison with four simulators. Comput. Methods Programs Biomed. 220, 106774. 10.1016/j.cmpb.2022.106774

Claron, J., Hingot, V., Rivals, I., Rahal, L., Couture, O., Deffieux, T., Tanter, M., Pezet, S., 2021. Large-scale functional ultrasound imaging of the spinal cord reveals in-depth spatiotemporal responses of spinal nociceptive circuits in both normal and inflammatory states. Pain 162, 1047–1059. 10.1097/j.pain.0000000000002078

Delano, R.H., 1953. A Theory of Target Glint or Angular Scintillation in Radar Tracking. Proc. IRE 41, 1778–1784. 10.1109/JRPROC.1953.274368

Denis, L., Meseguer, E., Gaudemer, A., Jaklh, G., Bodard, S., Chabouh, G., Hervé, D., Vicaut, E., Amarenco, P., Couture, O., 2025. Transcranial ultrasound localization microscopy in moyamoya patients using a clinical ultrasound system. Theranostics 15, 4074–4083. 10.7150/thno.105427

Errico, C., Pierre, J., Pezet, S., Desailly, Y., Lenkei, Z., Couture, O., Tanter, M., 2015. Ultrafast ultrasound localization microscopy for deep super-resolution vascular imaging. Nature 527, 499–502. 10.1038/nature16066

Frangi, A.F., Niessen, W.J., Vincken, K.L., Viergever, M.A., 1998. Multiscale vessel enhancement filtering, in: Wells, W.M., Colchester, A., Delp, S. (Eds.), Medical Image Computing and Computer-Assisted Intervention — MICCAI’98. Springer, Berlin, Heidelberg, pp. 130–137. 10.1007/BFb0056195

Garcia, D., 2022. SIMUS: An open-source simulator for medical ultrasound imaging. Part I: Theory & examples. Comput. Methods Programs Biomed. 218, 106726. 10.1016/j.cmpb.2022.106726

Ghigo, N., Ramos-Palacios, G., Bourquin, C., Xing, P., Wu, A., Cortés, N., Ladret, H., Ikan, L., Casanova, C., Porée, J., Sadikot, A., Provost, J., 2024. Dynamic Ultrasound Localization Microscopy Without ECG-Gating. Ultrasound Med. Biol. 50, 1436–1448. 10.1016/j.ultrasmedbio.2024.05.023

Heiles, B., Chavignon, A., Hingot, V., Lopez, P., Teston, E., Couture, O., 2022. Performance benchmarking of microbubble-localization algorithms for ultrasound localization microscopy. Nat. Biomed. Eng. 6, 605–616. 10.1038/s41551-021-00824-8

Hingot, V., Errico, C., Heiles, B., Rahal, L., Tanter, M., Couture, O., 2019. Microvascular flow dictates the compromise between spatial resolution and acquisition time in Ultrasound Localization Microscopy. Sci. Rep. 9, 2456. 10.1038/s41598-018-38349-x

Huang, C., Zhang, W., Gong, P., Lok, U.-W., Tang, S., Yin, T., Zhang, X., Zhu, L., Sang, M., Song, P., Zheng, R., Chen, S., 2021. Super-resolution ultrasound localization microscopy based on a high frame-rate clinical ultrasound scanner: an in-human feasibility study. Phys. Med. Biol. 66. 10.1088/1361-6560/abef45

Iadecola, C., Nedergaard, M., 2007. Glial regulation of the cerebral microvasculature. Nat. Neurosci. 10, 1369–1376. 10.1038/nn2003

Ilovitsh, T., Ilovitsh, A., Foiret, J., Fite, B.Z., Ferrara, K.W., 2018. Acoustical structured illumination for super-resolution ultrasound imaging. Commun. Biol. 10.1038/s42003-017-0003-5

Jensen, J.A., 1996. Estimation of Blood Velocities Using Ultrasound: A Signal Processing Approach. Cambridge University Press, Cambridge, UK.

Jensen, J.A., Naji, M.A., Præsius, S.K., Taghavi, I., Schou, M., Hansen, L.N., Andersen, S.B., Søgaard, S.B., Panduro, N.S., Sørensen, C.M., Nielsen, M.B., Gundlach, C., Kjer, H.M., Dahl, A.B., Tomov, B.G., Ommen, M.L., Larsen, N.B., Thomsen, E.V., 2024. Super-Resolution Ultrasound Imaging Using the Erythrocytes—Part I: Density Images. IEEE Trans. Ultrason. Ferroelectr. Freq. Control 71, 925–944. 10.1109/TUFFC.2024.3411711

Jones, N.W., Raine-Fenning, N., Bugg, G., 2011. 3D Power Doppler in Obstetrics. Fetal Matern. Med. Rev. 22, 1–24. 10.1017/S0965539510000136

Kim, J., Lowerison, M.R., Sekaran, N.V.C., Kou, Z., Dong, Z., Oelze, M.L., Llano, D.A., Song, P., 2022. Improved Ultrasound Localization Microscopy Based on Microbubble Uncoupling via Transmit Excitation. IEEE Trans. Ultrason. Ferroelectr. Freq. Control 69, 1041–1052. 10.1109/TUFFC.2022.3143864

Kou, Z., Lowerison, M.R., You, Q., Wang, Y., Song, P., Oelze, M.L., 2024. High-Resolution Power Doppler Using Null Subtraction Imaging. IEEE Trans. Med. Imaging 43, 3060–3071. 10.1109/TMI.2024.3383768

Kou, Z., Zhao, Y., Liu, M., Miller, R.J., Oelze, M.L., 2026. Short-Acquisition Contrast-Free Super-Resolution Microvascular Imaging in Rabbit Kidney. arXiv preprint arXiv:2606.02782.

Lam, L., Lee, S.-W., Suen, C.Y., 1992. Thinning methodologies-a comprehensive survey. IEEE Trans. Pattern Anal. Mach. Intell. 14, 869–885. 10.1109/34.161346

Leconte, A., Porée, J., Rauby, B., Wu, A., Ghigo, N., Xing, P., Lee, S., Bourquin, C., Ramos-Palacios, G., Sadikot, A.F., Provost, J., 2025. A Tracking Prior to Localization Workflow for Ultrasound Localization Microscopy. IEEE Trans. Med. Imaging 44, 698–710. 10.1109/TMI.2024.3456676

Ledoux, L.A.F., Brands, P.J., Hoeks, A.P.G., 1997. Reduction of the Clutter Component in Doppler Ultrasound Signals Based on Singular Value Decomposition: A Simulation Study. Ultrason. Imaging 19, 1–18. 10.1177/016173469701900101

Lee, S.A., Leconte, A., Wu, A., Kinugasa, J., Palacios, G.R., Porée, J., Sadikot, A.F., Linninger, A., Provost, J., 2026. Assessing cerebral capillary function and stalling using single capillary reporters in ultrasound localization microscopy. Proc. Natl. Acad. Sci. 123, e2509564123. 10.1073/pnas.2509564123

Lei, S., Zhang, C., Zhu, B., Gao, Z., Zhang, Q., Liu, J., Li, Y., Zheng, H., Ma, T., 2023. In vivo ocular microvasculature imaging in rabbits with 3D ultrasound localization microscopy. Ultrasonics 133, 107022. 10.1016/j.ultras.2023.107022

Lin, Q., Ren, X., Zhou, B., Wang, J., Liu, X., 2026. Ultrasound Localization Microscopy Learned from power doppler by uncertainty frequency density estimation and semantic consistency awareness. Med. Image Anal. 111, 104055. 10.1016/j.media.2026.104055

Lowerison, M.R., Vaithiyalingam Chandra Sekaran, N., Dong, Z., Chen, X., You, Q., Llano, D.A., Song, P., 2024. Super-Resolution Ultrasound Reveals Cerebrovascular Impairment in a Mouse Model of Alzheimer’s Disease. J. Neurosci. 44, e1251232024. 10.1523/JNEUROSCI.1251-23.2024

Macé, E., Montaldo, G., Cohen, I., Baulac, M., Fink, M., Tanter, M., 2011. Functional ultrasound imaging of the brain. Nat. Methods 8, 662–664. 10.1038/nmeth.1641

McCall, J.R., Santibanez, F., Belgharbi, H., Pinton, G.F., Dayton, P.A., 2023. Non-invasive transcranial volumetric ultrasound localization microscopy of the rat brain with continuous, high volume-rate acquisition. Theranostics 13, 1235–1246. 10.7150/thno.79189

Naji, M.A., Taghavi, I., Schou, M., Præsius, S.K., Hansen, L.N., Panduro, N.S., Andersen, S.B., Søgaard, S.B., Gundlach, C., Kjer, H.M., Tomov, B.G., Thomsen, E.V., Nielsen, M.B., Larsen, N.B., Dahl, A.B., Sørensen, C.M., Jensen, J.A., 2024a. Super-Resolution Ultrasound Imaging Using the Erythrocytes—Part II: Velocity Images. IEEE Trans. Ultrason. Ferroelectr. Freq. Control 71, 945–959. 10.1109/TUFFC.2024.3411795

Naji, M.A., Toulemonde, M., Yan, J., Riemer, K., Weinberg, P.D., Tang, M.-X., Jensen, J.A., 2024b. Transcutaneous Super-Resolution Ultrasound Imaging using Erythrocytes versus Microbubbles in a Rabbit Kidney, in: 2024 IEEE Ultrasonics, Ferroelectrics, and Frequency Control Joint Symposium (UFFC-JS). IEEE, Taipei, Taiwan, pp. 1–4. 10.1109/UFFC-JS60046.2024.10794000

Naji, M.A., Panduro, N.S., Tabatabaei Majd, S.M.M., Hansen, L.N., Taghavi, I., McDermott, A., Gundlach, C., Tomov, B.G., Nielsen, M.B., Sørensen, C.M., Jensen, J.A., 2025. Human lymph node microvascular imaging using a fast contrast-free super-resolution ultrasound technique. Sci. Rep. 15, 23061. 10.1038/s41598-025-08483-4

Osmanski, B.-F., Bercoff, J., Montaldo, G., Loupas, T., Fink, M., Tanter, M., 2014. Cancellation of Doppler intrinsic spectral broadening using ultrafast Doppler imaging. IEEE Trans. Ultrason. Ferroelectr. Freq. Control 61, 1396–1408. 10.1109/TUFFC.2014.3049

Ráth, A., Hansen, L.N., McDermott, A., Sørensen, C.M., Kjer, H.M., Gundlach, C., Dahl, A.B., Jensen, J.A., 2025. Rapid Directional Ultrasound Super-Resolution Flow Imaging using Erythrocytes, Hankel Decomposition, and Optical Flow, in: 2025 IEEE International Ultrasonics Symposium (IUS). IEEE, Utrecht, Netherlands, pp. 1–4. 10.1109/IUS62464.2025.11201802

Rauby, B., Ghigo, N., Ramos-Palacios, G., Leconte, A., Lee, S.A., Wu, A., Xing, P., Gulenko, O., Caron, L., Malescot, A., Martineau, E., Porée, J., Gasse, M., Rungta, R.L., Sadikot, A.F., Provost, J., 2026a. ULMShare: A Large-Scale In Vivo Ultrasound Localization Microscopy Dataset for Microvascular Imaging. arXiv preprint arXiv:2606.07851. 10.48550/arXiv.2606.07851

Rauby, B., Ghigo, N., Ramos-Palacios, G., Leconte, A., Lee, S.A., Wu, A., Xing, P., Gulenko, O., Caron, L., Malescot, A., Martineau, É., Porée, J., Gasse, M., Rungta, R., Sadikot, A., Provost, J., 2026b. ULMShare: A Large-Scale In Vivo Ultrasound Localization Microscopy Dataset for Microvascular Imaging [dataset]. Federated Research Data Repository. 10.20383/103.01822

Renaudin, N., Demené, C., Dizeux, A., Ialy-Radio, N., Pezet, S., Tanter, M., 2022. Functional ultrasound localization microscopy reveals brain-wide neurovascular activity on a microscopic scale. Nat. Methods 19, 1004–1012. 10.1038/s41592-022-01549-5

Secomb, T.W., 2017. Blood Flow in the Microcirculation. Annu. Rev. Fluid Mech. 49, 443–461. 10.1146/annurev-fluid-010816-060302

Sidhu, P., Cantisani, V., Dietrich, C., Gilja, O., Saftoiu, A., Bartels, E., Bertolotto, M., Calliada, F., Clevert, D.-A., Cosgrove, D., Deganello, A., D’Onofrio, M., Drudi, F., Freeman, S., Harvey, C., Jenssen, C., Jung, E.-M., Klauser, A., Lassau, N., Meloni, M., Leen, E., Nicolau, C., Nolsoe, C., Piscaglia, F., Prada, F., Prosch, H., Radzina, M., Savelli, L., Weskott, H.-P., Wijkstra, H., 2018. The EFSUMB Guidelines and Recommendations for the Clinical Practice of Contrast-Enhanced Ultrasound (CEUS) in Non-Hepatic Applications: Update 2017 (Short Version). Ultraschall Med. 39, 154–180. 10.1055/s-0044-101254

Smith, E., Azzopardi, C., Thaker, S., Botchu, R., Gupta, H., 2021. Power Doppler in musculoskeletal ultrasound: uses, pitfalls and principles to overcome its shortcomings. J. Ultrasound 24, 151–156. 10.1007/s40477-020-00489-0

Smith, C.A.B., Toulemonde, M., Lerendegui, M., Riemer, K., Malounda, D., Weinberg, P.D., Shapiro, M.G., Tang, M.-X., 2025. Enhanced Ultrasound Image Formation With Computationally Efficient Cross-Angular Delay Multiply and Sum Beamforming. Ultrasound Med. Biol. 51, 1523–1528. 10.1016/j.ultrasmedbio.2025.05.023

Wagner, M.G., 2020. Real-time thinning algorithms for 2D and 3D images using GPU processors. J. Real-Time Image Process. 17, 1255–1266. 10.1007/s11554-019-00886-7

Wagner, R.F., Smith, S.W., Sandrik, J.M., Lopez, H., 1983. Statistics of Speckle in Ultrasound B-Scans. IEEE Trans. Sonics Ultrason. 30, 156–163. 10.1109/T-SU.1983.31404

Wu, A., Porée, J., Ramos-Palacios, G., Ghigo, N., Bourquin, C., Leconte, A., Xing, P., Sadikot, A.F., Chassé, M., Provost, J., 2025. 3D transcranial Dynamic Ultrasound Localization Microscopy in the mouse brain using a Row-Column Array. IEEE Trans. Biomed. Eng. 1–12. 10.1109/TBME.2025.3598693

Xing, P., Perrot, V., Dominguez-Vargas, A.U., Porée, J., Quessy, S., Dancause, N., Provost, J., 2025. 3D ultrasound localization microscopy of the nonhuman primate brain. eBioMedicine 111, 105457. 10.1016/j.ebiom.2024.105457

Zhang, G., Harput, S., Hu, H., Christensen-Jeffries, K., Zhu, J., Brown, J., Leow, C.H., Eckersley, R.J., Dunsby, C., Tang, M.-X., 2019. Fast Acoustic Wave Sparsely Activated Localization Microscopy: Ultrasound Super-Resolution Using Plane-Wave Activation of Nanodroplets. IEEE Trans. Ultrason. Ferroelectr. Freq. Control 66, 1039–1046. 10.1109/TUFFC.2019.2906496

Zhang, G., et al., 2026. Contrast-Free Microvascular and Functional Brain Imaging by Sparse Deconvolution of Ultrafast Power Doppler. bioRxiv preprint. 10.64898/2026.09.10.750681

Zhu, J., Rowland, E.M., Harput, S., Riemer, K., Leow, C.H., Clark, B., Cox, K., Lim, A., Christensen-Jeffries, K., Zhang, G., Brown, J., Dunsby, C., Eckersley, R.J., Weinberg, P.D., Tang, M.-X., 2019. 3D Super-Resolution US Imaging of Rabbit Lymph Node Vasculature in Vivo by Using Microbubbles. Radiology 291, 642–650. 10.1148/radiol.2019182593

