## Supplemental figures for "DREAM: Doppler Ridges Enhancement and Accumulation Mapping for Ultrasound Imaging of Small Vessels"

### Supplementary Figures

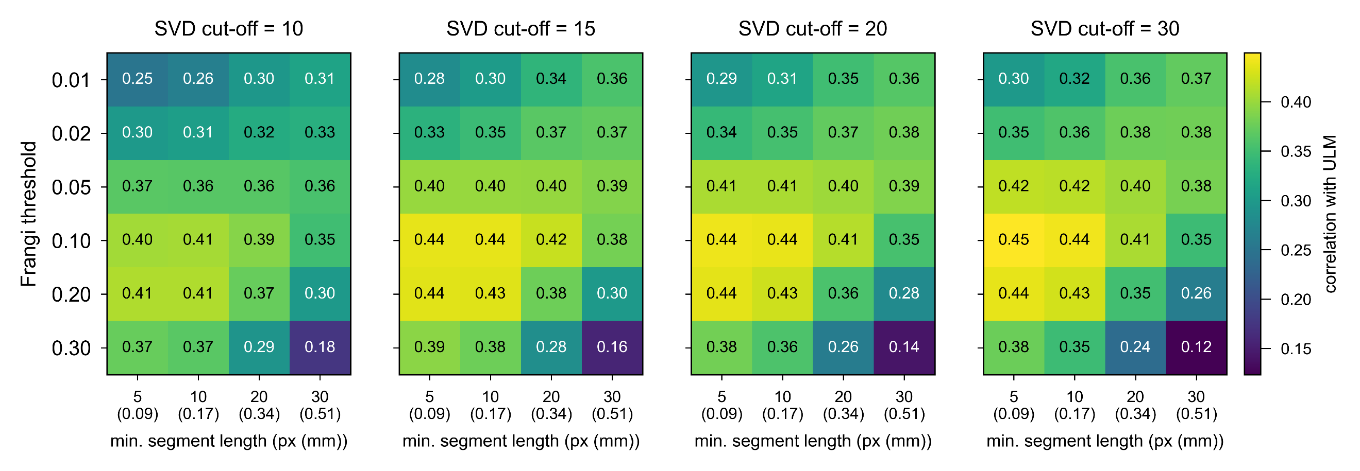

**Supplementary Figure S1:** Influence of the DREAM parameters on the rat kidney. Pearson correlation coefficient between the DREAM map (absolute difference between the two flow directions) and the ULM image, both log-compressed and resampled on a common grid of 8.6 μm, computed on the whole image, as a function of the Frangi vesselness threshold (rows, 0.01 to 0.30) and of the minimum segment length (columns, 5 to 30 interpolated pixels, i.e. 0.09 to 0.51 mm), for an SVD cut-off of 10, 15, 20 and 30 singular vectors (blocks of 400 frames) (panels from left to right).

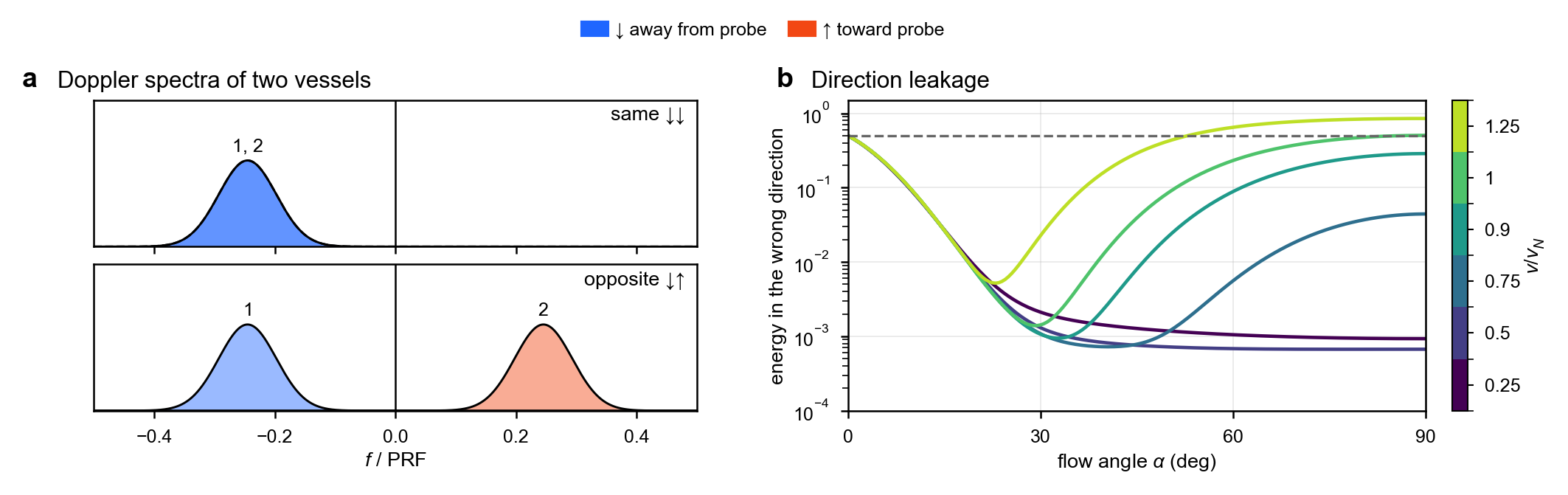

Supplementary Figure S2: Flow directions in the model. (a) Doppler spectra of two neighboring vessels (v = 0.5v_N_) with the same (top) or opposite (bottom) flow directions. (b) Share of the Doppler energy of a vessel in the wrong direction channel versus its flow angle α from the lateral axis, for six speeds.

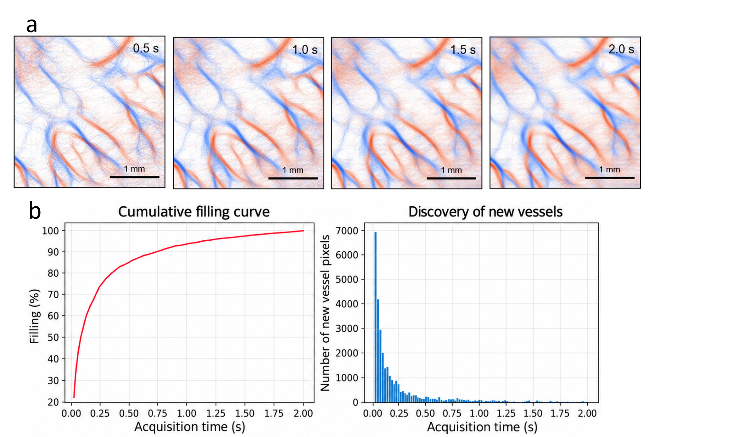

Supplementary Figure S3: Evolution of DREAM with acquisition time (rat kidney). (a) DREAM maps after 0.5, 1.0, 1.5 and 2.0 s. (b) Cumulative filling of the final vessel map and number of new vessel pixels per time step, as a function of acquisition time.

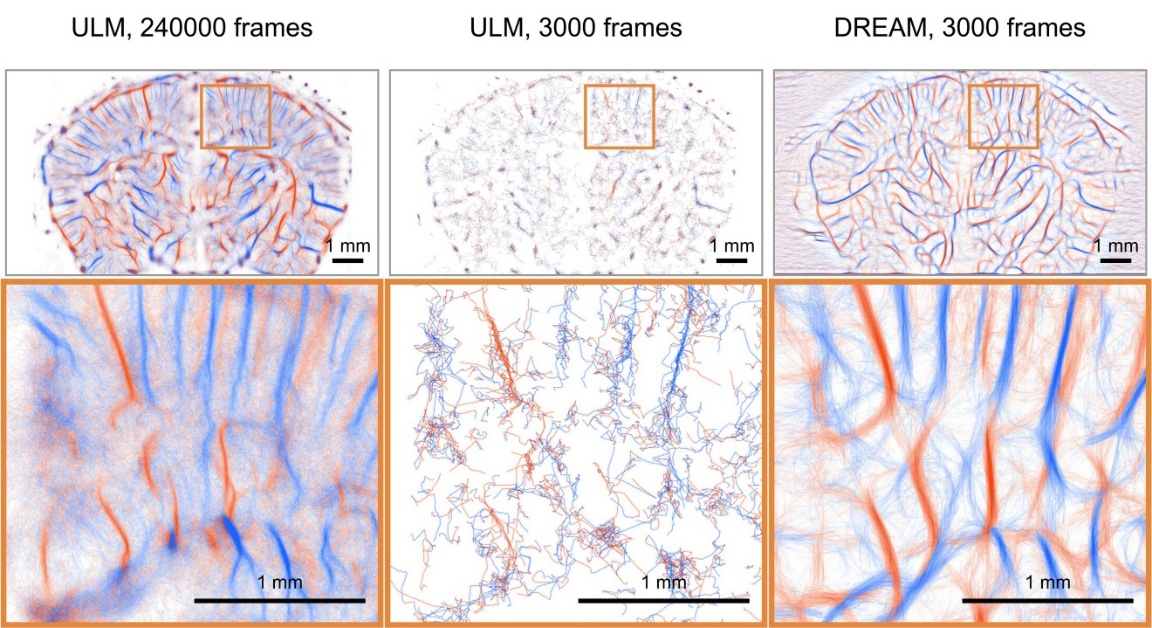

Supplementary Figure S4: Mouse brain (Fig. 7): ULM over the whole acquisition (240000 frames, 4 min), ULM over the same 3000 frames (3 s) as DREAM, and DREAM (3000 frames). Top: whole brain, bottom: dorsal cortex (orange boxes). ULM is designed to build a complete map over minutes: over 3 s, it showed only fragments of the large vessels. Scale bars: 1 mm.
